# Persistent injury triggers regeneration through amplified wound responses

**DOI:** 10.64898/2026.12.03.770612

**Authors:** Qingxu Guan, Christian P. Petersen

**Affiliations:** Department of Molecular Biosciences, Northwestern University, Evanston, Illinois, USA

## Abstract

Regeneration replaces missing tissues on demand, requiring detection of minor injuries repaired through simple wound healing versus major injuries resolved by blastema formation. Wound-induced genes drive blastema outgrowth and patterning, but minor injuries also upregulate them without regeneration. Therefore, how organisms selectively regenerate after tissue removal remains unclear. We find planarians commit to regeneration through attaining time-dependent wound-induced transcriptional activation levels. RNAseq and smFISH revealed amputations cause higher and longer injury-induced transcriptional activation, with muscle-expressed Wnt regulators strongly differentially expressed. Forcing incisions open during a 2-3 day critical period amplified injury responses, causing ectopic regeneration. RNAi experiments determined wound-induced Wnt genes only act in regeneration, although all injuries activate them. Therefore, sustained injury responses, not missing tissue, quantitatively regulate the decision to trigger regenerative outgrowth.

## Main Text

In regenerative organisms, tissue removal triggers injury-induced signaling and transcriptional responses to form an outgrowing blastema that replaces missing parts. However, the molecular processes involved in regeneration initiation closely mirror responses to minor injuries that instead resolve by simple wound healing without blastema formation. For example, universal injury signals such as pErk are essential for regeneration across many organisms (*1–5*), but pErk is activated in planarians and acoels both at major wounds like amputation that result in regeneration and also at minor incision wounds repaired without blastema formation (*1, 3*), and is also activated by injury in organisms with lower regenerative capacity such as *Mus musculus* (*6*). Additionally, a substantial fraction of genes transcriptionally activated during axolotl limb regeneration or planarian head or tail regeneration are also induced by incisions that do not remove tissue (*7–9*). Therefore, while regeneration across species requires wound-induced genes (*2, 10–16*), the determinants leading to blastema formation only after major injuries remain enigmatic.

We hypothesized that the decision to regenerate versus undergo wound healing might be quantitatively encoded in the transcriptional wound responses dependent on tissue removal. To systematically assess differences in injury-induced gene expression between regeneration and wound healing, we analyzed wound gene expression programs using a previously generated bulk RNAseq dataset comparing expression from tissue near wound sites generated from incisions versus amputations from 0 to 48 hours (*17, 18*). This dataset identified significant regeneration-activated expression for 117/129 previously described amputation-induced genes (*8, 9*) (Figure 1A, Figure S1A-B, Supplemental Data 1). We confirmed prior findings that the majority of these genes (>70%) are also activated at incision sites that resolve by simple wound healing (*8, 9*) (Figure S1B). However, inspecting expression behavior as heatmaps (Figure 1A, Figure S1A), or overlayed line plots showing log2FC expression scaled by each gene (Figure 1B), suggested that amputations induce gene expression at systematically higher levels, and for a longer period of time, than incision sites. To evaluate this hypothesis, we first determined the maximum log2FC activation level across each timeseries for head or tail regeneration after amputation versus incision sites (Figure S1C-D). Most genes indeed had higher maximal activation levels in amputation versus incision conditions (two-tailed paired t-test, p=2.2E-16 for head regeneration versus incision and p=4.2E-4 for tail regeneration versus incision). Modeling the activation of each gene with impulse functions, we extracted the maximum activation as well as the onset and offset activation times (Figure 1C, Figure S3-S4). Compared to amputations, wound healing elicited consistently lower maximum expression levels (p=2.91E-7, Wilcoxon signed-rank test). In addition, confirming prior studies (*8*), wound healing also resulted in a systematically earlier offset time compared to amputations (p=2.39E-9, Wilcoxon signed-rank test) (Figure 1C, Figure S3-S4). Together, planarians activate a common set of genes following wound healing and amputations, and in aggregate increase both the intensity and duration of wound-induced gene expression as a precursor to regeneration.

**Figure 1.**
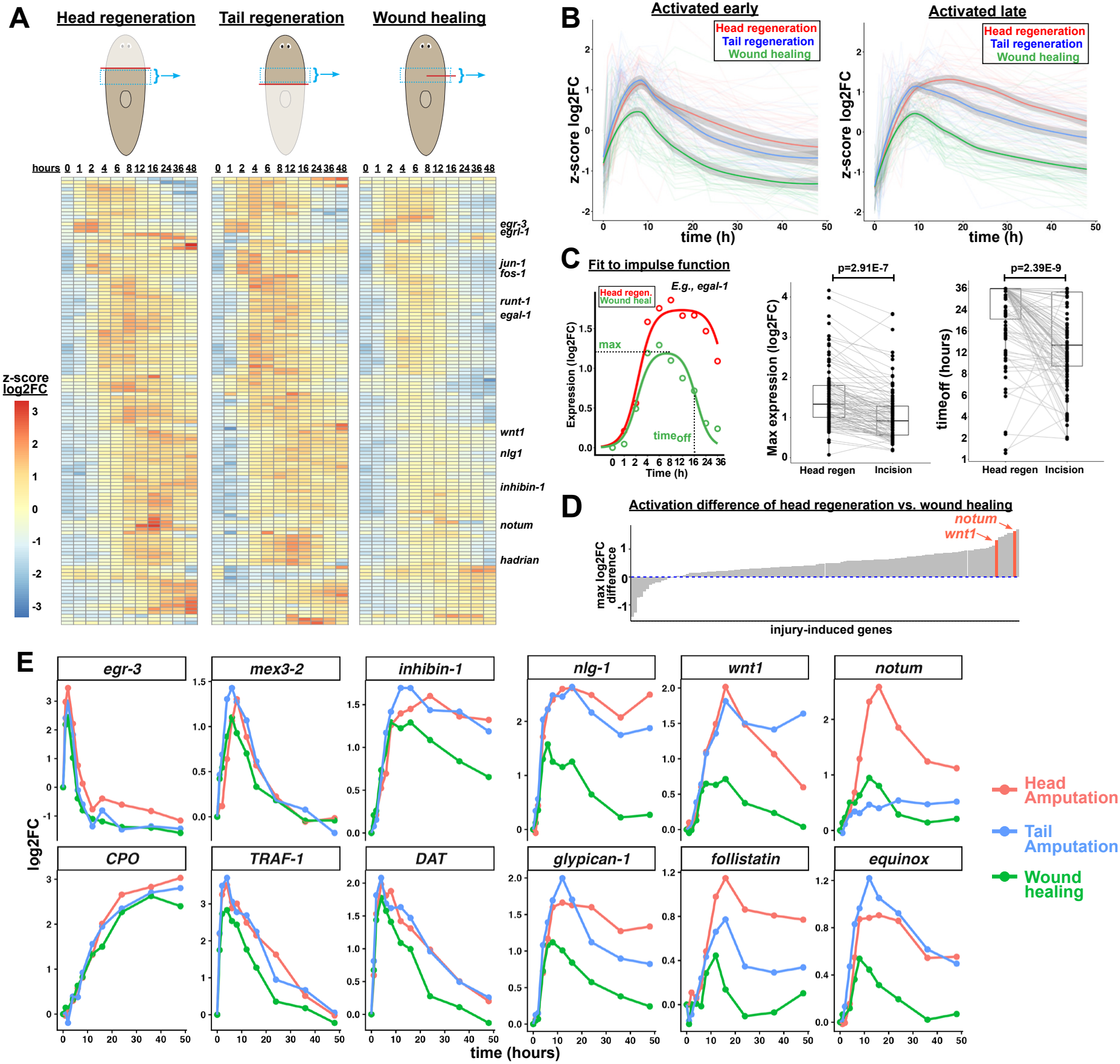
Regeneration amplifies and extends a transcriptional response shared with wound healing. (A) Bulk RNAseq analysis from tissue taken near injury sites from animals undergoing head regeneration, tail regeneration, or wound healing after incision injury. Heatmap shows z-score normalization across the rows of all combined experiments of relative log2FC expression values normalized to the 0-hour conditions for each type of injury. A set of 129 known regeneration-induced genes are plotted, with individual annotated genes shown on the right. (B) Plots showing overlay of z-score adjusted log2FC expression values and trendline of averaged expression across all genes previously identified as activated early (before 6 hours) or late (after 6 hours)^8^. Wound healing involves an apparent lower activation level and earlier inactivation time for both categories. (C) Activation profiles were fit to impulse functions for each gene in each condition, and the maximum activation and characteristic impulse off time determined. Left, example plot of the *egalitarian* gene (*egal-1*), with overlay of RNAseq data points (circles) and fitted impulse functions (lines) from head regeneration (red) versus wound healing (green), along with labels of maximum expression and off-time calculated from the wound healing dataset. Right, plots showing maximum expression and off-time across all genes, with dots representing parameters from each gene and lines connecting the same genes during head regeneration versus incision. P-values were measured using two-tailed Wilcoxon signed-rank tests. (D) Ordered bar graph plotting the difference in maximum activation between head regeneration after amputation and wound healing after incision, indicating *notum* and *wnt1* were among the top genes most differentially regulated (plots with all gene labels shown in Figure S4). (E) Plots of individual gene expression showing variation in the differences between amputation and incision responses, with some factors expressed more strongly in regeneration contexts (e.g., *wnt1, notum, nlg-1, equinox, glypican-1),* and others showing intermediate (e.g., *inhibin-1, TRAF-1, DAT),* or minimal differences (e.g., *CPO, mex3-2*).

The differential response to amputations versus incisions showed variation across genes. Plotting the difference between the maximum activation levels after amputation versus incisions as a histogram determined that some genes underwent a relatively greater activation level at amputation sites (Figure S1C). Ordering each gene by their expression differences between head or tail amputation versus incisions identified factors most strongly activated specifically in regeneration (Figure 1D, Figure S4). Components of Wnt signaling were among the top 10 genes with the most expression activation differences, including *wnt1* and *notum* factors known to regulate head and tail regeneration (*11, 19*). In the RNAseq dataset, *wnt1* was preferentially induced early in both head and tail regeneration compared to incisions (Figure 1E). *notum* is only activated at anterior-facing wounds (*19*) and was among the top genes preferentially induced early in head regeneration versus incision sites (Figure 1E). Other general or planarian-specific Wnt regulators expressed from muscle were also strongly upregulated preferentially after amputations, including *sfrp-1, wntless, sp5,* and *egal-1* (Figure S5) (*20, 21*). This approach also detected some wound-induced responses showing overall greater similarity between amputation and incision, including *carboxypeptidase O* (*CPO*) and *mex3-2*, and genes that displayed reduced but still substantial activation at incisions, such as *TRAF-1, egr3,* and *inhibin-1* (Figure 1E)*. inhibin-1* is expressed from muscle cells (*22*), arguing against a possible model in which muscle cells respond to amputations to elevate expression of all generically injury-induced genes within that cell type. Plots of individual gene activation confirmed that all well-described wound-induced regeneration regulatory factors were activated at incision sites, including *equinox* (*23*)*, follistatin* (*10*)*, nlg-1* (*9*)*, runt-1* (*9*), and *egrl* (*9*), with varying levels of difference at either early or late times (Figure 1E, Figure S5). Together, this analysis argues that regenerative responses to amputation likely involve higher upregulation of a subset of genes also induced by minor injuries.

Given the prominent role of *wnt1* and *notum* to mediate head and tail regeneration, along with their strong differential induction at amputations versus incisions, we focused subsequent analysis on these two genes. We optimized a single-molecule FISH procedure for planarians in order to test whether amputation sites have more *wnt1+* and *notum+* cells or higher expression per cell, compared to incision sites. *wnt1* is expressed prominently at the posterior dorsal midline in uninjured animals, so we used this specificity to optimize staining and imaging procedures. smFISH detected *wnt1* transcripts localizing to cells present as expected at the posterior dorsal midline and were labeled with antisense and not sense-strand probes (Figure S6A-B). To verify that spots represent detection of *wnt1* transcripts, experiments hybridizing non-overlapping *wnt1* probe sets labeled with different fluorophores showed co-localization (Figure S6C). We implemented an analysis pipeline based on the FISH-Quant v2 package (*24*), assigned spots to cells using Hoechst labeling to approximate cell territories, and validated the accuracy of the method against manual ground-truth scorings (spot counting IOU=0.96, cell segmentation IOU=0.86) (Figure S7A-C).

We next applied this method to quantify the expression dynamics of *wnt1* and *notum* activation at amputation sites versus incision wound sites at 0-hours, 6-hours, and 12-hours after each injury across biological replicates for each condition (Figure 2A-F, Figure S8A-C). 0-hour samples served as negative controls, and such samples had few or no visibly identifiable smFISH spots. By 6 hours, *wnt1* smFISH spots were identifiable in cells near both types of injury sites but with visibly higher numbers at amputation sites. By 12 hours, mRNA spot counts appeared to be higher at amputation sites but were still detectable at incision sites. Using the cell segmentation pipeline described above, we also compared distributions of the per-cell expression levels of *wnt1*. Displaying the segmented ROIs color-coding according to number of *wnt1* smFISH spot number visually confirmed that responsive cells near amputation sites express higher numbers of *wnt1* transcripts than those near incision sites, even by 6 hours after injury (Figure 2B). To quantify differences in expression across replicates and conditions in theses samples, we modeled the decision to activate (i.e., number of mRNA spots greater than 0) as a logistic function and the abundance of mRNAs per cell following activation as a zero-truncated negative-binomial distribution (see Methods). Analysis of *wnt1* transcripts per cell confirmed that amputation and incision caused cells near injury sites to activate expression of *wnt1*, and amputations caused a much greater extent of expression than incision sites at both 6 hours and at 12 hours (Figure 2E, Figure S8A-C).

**Figure 2.**
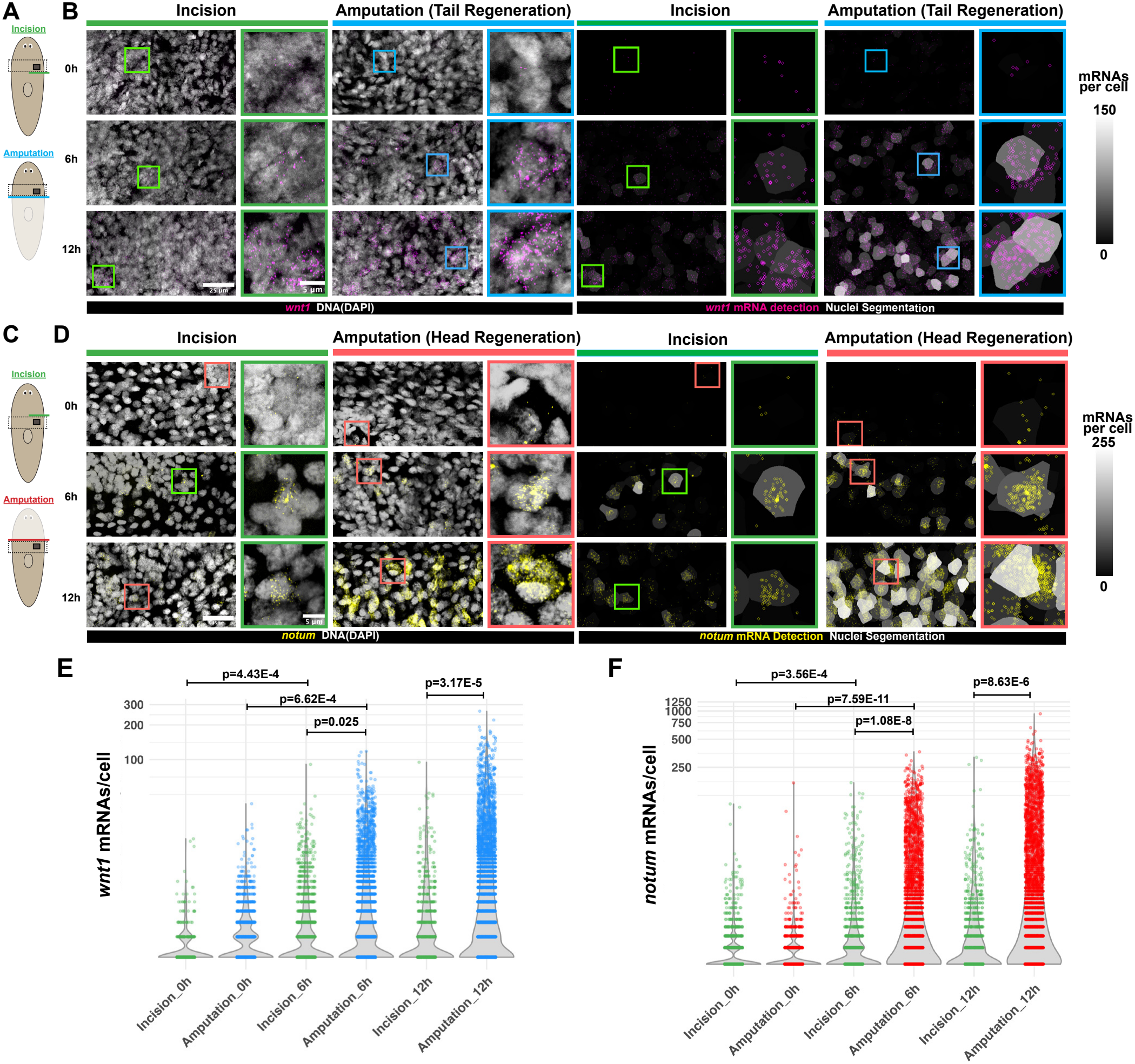
Cells at wound sites activate greater expression of *wnt1* and *notum* in regeneration versus wound healing. (A-D) Single-molecule FISH to detect *wnt1* (A-B) or *notum* (C-D) in regeneration after amputation versus wound healing after incision. Regions encompassing the length of each wound site and extending ∼300 microns away were collected across replicates for each surgical treatment and at three timepoints following injury. (A, C) Cartoons show region imaged (dotted boxes), surgeries (green, blue, red lines), and location of imaged panels in (B) and (D) (gray boxes). (B, D) Left panels show ∼100 x 75 micron regions and insets show a 15×15micron region with representative cells. Right panels show overlay of detected mRNA spots, and segmented nuclei ROIs are labeled by number of assigned spots in grayscale indicated in the legend to the right. Expression of *wnt1* and *notum* was detectable at 6-12 hours at incision sites but appeared stronger at amputation sites. (E-F) Scatterplots of mRNA spots per cell summed across replicates, overlayed with violin plots showing spot density, and plotted on a log scale. Tukey-adjusted P-values were computed through a negative-binomial model comparing expression differences in the distribution of mRNA positive cells across the biological replicates for each condition (see Methods). Data showing mRNA spots per cell for each biological replicate are shown in Figure S8. Scale bars, 25 microns for main panels and 5 microns for insets, with similar panel types displaying the same scale.

We conducted similar experiments in order to quantify the activation of *notum* expression using smFISH at 0, 6, and 12 hours of anterior-facing amputation sites versus incision sites (Figure 2C-D). As expected from prior analysis using tyramide FISH (*19*), smFISH detected *notum* expression preferentially at the anterior-facing tissue located posterior to the incision site by 6 hours. Similar to results observed with *wnt1* expression above, *notum* smFISH spots appeared more abundant at amputation sites than incision sites at both 6 hours and 12 hours post-injury. Quantification of total numbers of spots confirmed the higher level of *notum* expression in amputations versus incisions. ROIs color-coded by number of transcripts showed much higher expression of *notum* in cells near anterior-facing amputation sites than at incision sites at both 6 and 12 hours after injury. Quantification of numbers of transcripts per cell similarly showed that both amputation and incision induced expression of *notum,* but amputation sites produced a much higher abundance of *notum* transcripts per cell (Figure 2F). Together, these results indicate that individual cells near injury sites selectively respond to amputations versus incisions by amplifying levels of injury-induced *wnt1* and *notum*.

Regeneration begins with tissue removal, so we reasoned that animals could in principle detect missing tissue as a trigger for elevating the wound response and initiating regeneration. To examine this possibility, we performed incisions that did not remove any tissue and prevented wound edges from sealing by immobilizing animals for 3 days in low-melt agarose and minimizing their movement by maintaining them at 15 degrees Celsius (compared to typical planarian culture conditions of 19-20 degrees Celsius) (Figure S9A). 89% (17/19 animals) of such wound sites were still separated 2 days after the 3-day immobilization period, and most (66%, 8/12 animals) had sealed together after a subsequent 5 days in culture (Figure 3A). By 20 days, 40/68 of animals treated in this way formed small protrusions emerging from these wound sites, while 7/68 animals regenerated ectopic tails and 5/68 regenerated ectopic heads. One animal (1/68) formed both an ectopic head and ectopic tail (Figure 3B). Ectopic heads contained eyes and expressed the anterior marker *sFRP-1,* while ectopic tails expressed the posterior marker *fzd4* (Figure 3C). By contrast, matched control animals treated with incisions and incubation in normal planarian media at 15 degrees all healed without producing outgrowths (Figure 3A). The ability to prompt ectopic regeneration by manipulating the healing process at incision sites indicates that regeneration of heads or tails in planarians does not depend on missing tissue.

**Figure 3.**
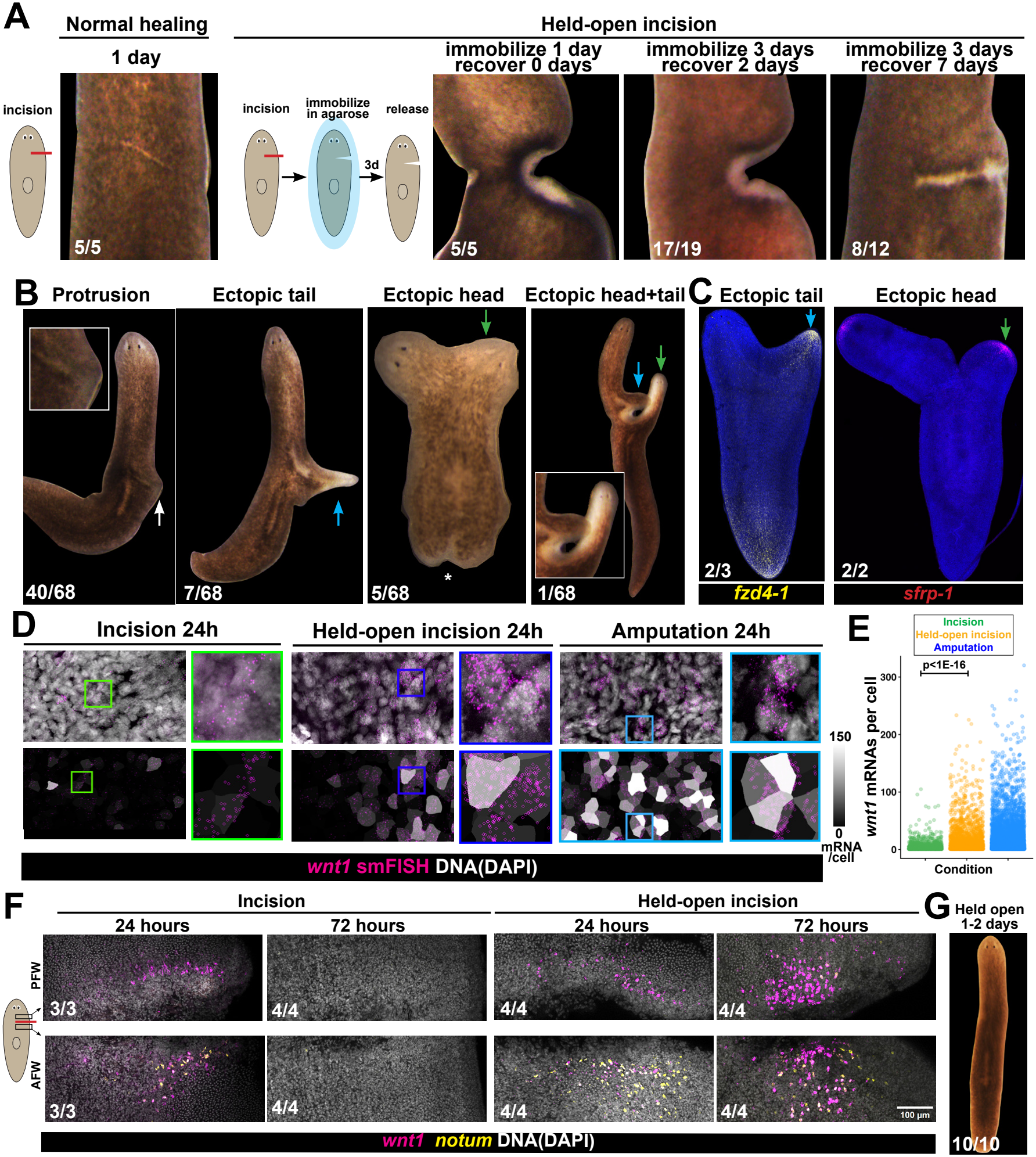
Sustained injury causes ectopic regeneration without tissue removal. (A) Images of animals after surgical incision with or without immobilization in agarose at the indicated times and kept at 15 degrees Celsius. Under normal conditions, incisions heal by rejoining opposing wound edges. Immobilization in agarose for 1 day (5/5 animals) or 3 days (17/19 animals) prolonged the period of wound edge reassociation. Most animals immobilized for 3 days ultimately moved wound edges together by 7 days but deformations to tissue near the wound site were visible (8/12 animals). (B) By day 20, a majority of animals immobilized for the initial 3-day period ultimately grew protrusions that could not be assigned as heads or tails (40/68 animals), while some grew ectopic tails (7/68 animals), or ectopic heads (5/68 animals), or both a head and a tail (1/68 animals) from the wound site. Asterisk, all animals in this category underwent posterior fission prior to imaging. (C) In situ hybridizations detecting expression posterior marker *fzd-4* in animals with presumptive ectopic tails (blue arrow) and anterior marker *sFRP-1* in animals with ectopic heads (green arrow). (D) smFISH detecting *wnt1* at 24 hours as in Figure 2 in animals undergoing healing after normal incision, after immobilization in agarose for 24 hours (held-open incision), or after amputation, all at 15 degrees Celsius. Top panels show images of *wnt1* smFISH signal, bottom panels show detected spots overlayed with segmented nuclei colored in grayscale by number of spots per ROI (scale shown on right). (E) Scatterplot of spot counts per cell aggregation across 4 biological replicates per condition, and Tukey-adjusted p-value was computed through a negative-binomial model testing differences in the distribution of spots per cell across biological replicates between conditions (See Methods). Graphs of individual replicates are shown in Figure S9. (F) Tyramide FISH detecting *wnt1* and *notum* after anterior incision and normal healing or holding the wound open by immobilization in agarose for 24 or 72 hours. (G) Animals undergoing agarose immobilization for 1-2 days after incisions healed the wound normally without forming protrusions (5/5 animals in each condition). Scorings indicate number of animals with the appearance of the image displayed.

To probe the relationship between ectopic regeneration and wound responses, we examined expression of *wnt1* and *notum* at held-open incision sites. Immobilization of incised animals in agarose at 15 degrees for 24 hours resulted in high levels of *wnt1* expression as detected by smFISH, similar to levels detected at amputation sites, while matched controls undergoing normal healing had low levels of *wnt1* (Figure 3D). Quantification of these differences found a significant increase in the abundance of *wnt1* transcripts at held-open incision sites versus normal incision sites (Figure 3E, Figure S9B-F). Conventional FISH using tyramide amplification, which likely saturates per-cell mRNA signal, confirmed that preventing wound fusion at incision sites for 72 hours resulted in sustaining the expression of *wnt1* and *notum* through that time, while control animals ceased expression of these genes by this time (Figure 3F). Together, preventing wound closure is sufficient to elevate and sustain the wound response, and this treatment also triggers regeneration.

We next used the paradigm of ectopic regeneration to examine the importance of either the higher amplitude and/or longer duration of the pro-regenerative wound response. Immobilizing animals for only 24 or 48 hours after incision resulted in no occurrences of ectopic regeneration (5/5 animals in each condition) (Figure 3G), despite the elevated expression of injury-activated *wnt1* at this time point (Figure 3D-E). By contrast, ectopic regeneration only occurred when incisions were held open for 3 days (53/68 animals) (Figure 3B). Therefore, ectopic regeneration involves a critical step occurring between 48-72 hours (p=0.0018, two-tailed Fisher’s exact test). These results together indicate that elevating the early generic wound response for short periods is likely insufficient for regeneration, but regeneration instead strongly correlates with a wound response that can occur over an extended period of time. The fact that delayed healing can elicit regeneration of otherwise non-regenerative wounds furthermore suggests that completion of wound repair might normally cause cessation of an otherwise default regenerative program activated by injury.

The relatively late critical time for regeneration determination suggested that early wound-induced expression of *wnt1* and *notum* at non-regenerative wounds might not be functional in promoting tail or head regeneration in these contexts. Alternatively, given that incision sites in *beta-catenin(RNAi)* animals regenerate ectopic heads (*25*), it is possible that the low levels of *wnt1* and *notum* induced at normal incisions compete equally to result in a failure of both head or tail regeneration from these types of wounds. To test these possibilities, we performed RNAi to inhibit *wnt1* and *notum* then compared the phenotypic outcomes of ectopic head or tail outgrowth under amputation, normal incision, and incisions held open for 3 days prior to recovery (Figure 4A-D). Under these conditions, *wnt1* RNAi in amputated animals led to a high penetrance of animals regenerating posterior-facing heads rather than tails (79%, 11/14 animals), while all control RNAi amputated animals regenerated normally (100%, 15/15 animals) (Fig 4A). A similar requirement for *wnt1* to prevent head regeneration was observed in animals treated with held-open incisions. A majority of control animals with incisions held open for 3 days formed small protrusions that were neither heads nor tails (59%), and others underwent similar frequencies of ectopic head (10%) or ectopic tail (7%) regeneration. By contrast, *wnt1(RNAi)* animals treated with held-open incisions only formed ectopic heads, and at a greater overall frequency (70%, 7/10 animals) (p=0.0001, two-tailed Fisher’s exact test) and none formed tails (0%, 0/10 animals) (Figure 4C, 4D). However, no ectopic head or tail regeneration was observed from incised *wnt1(RNAi)* animals that underwent normal wound healing (Figure 4B, 4D). Therefore, although *wnt1* is expressed at all of the above injury sites, *wnt1* inhibition leads to head regeneration only in contexts that permit regenerative outgrowth. Similar results were obtained from analysis of *notum* function in these contexts. The majority of the amputated *notum(RNAi)* animals regenerated anterior tails rather than heads (93%, 14/15 animals), and *notum(RNAi)* animals treated with held-open incisions only underwent ectopic tail regeneration (50%, 18/36 animals) rather than ectopic head regeneration (0%, 0/36 animals) (Figure 4A, 4C, 4D). By contrast, *notum(RNAi)* animals given incisions that healed normally did not undergo any ectopic regeneration (100%, 10/10 animals), despite forming ectopic anterior photoreceptors, a phenotype attributable to successful homeostatic inhibition of this gene (*26*) (Figure 4B, D). Therefore, although *wnt1* and *notum* are activated at non-regenerative wound sites as part of a generic injury response, they only function to promote head and tail regeneration under conditions enabling an elevated and sustained injury response. Together, these results suggest that while all injury types promote a common expression program, regeneration is only triggered under conditions that allow the extended amplification of this response over time (Figure 4E).

**Figure 4.**
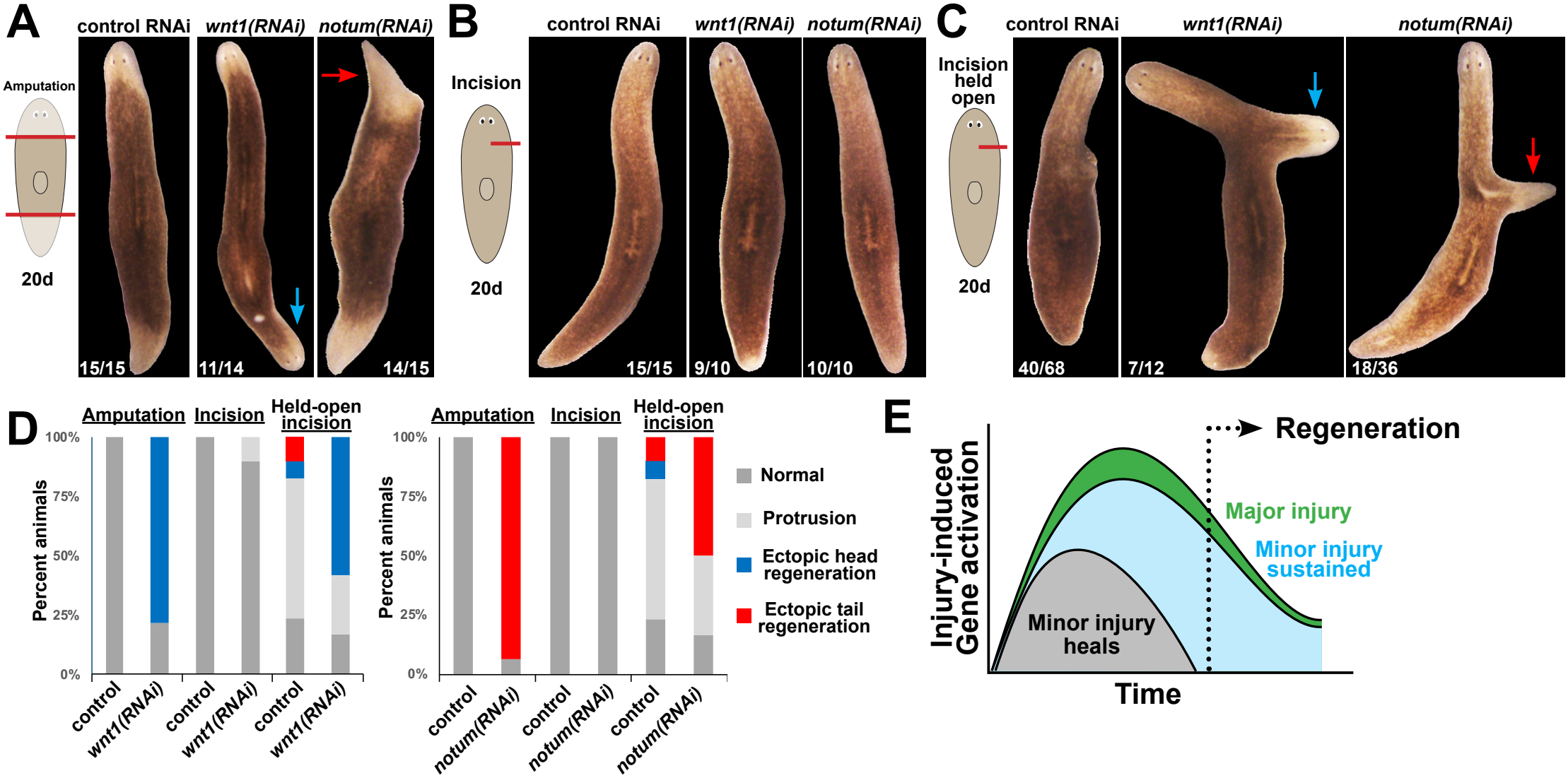
Genes induced generically at any injury site selectively control blastema outgrowth at regenerative wounds. (A-C) *wnt1* and *notum* were inhibited by RNAi and animals subjected to amputation (A), incision with normal healing (B), or incisions held-open by immobilization in agarose for 3 days (C), all kept at 15 degrees Celsius post-surgery, followed by scoring of head or tail regeneration at the wound sites at 20 days. Scorings indicate numbers of animals displaying the phenotype shown. (D) Summary of phenotype penetrance as shown after each treatment organized by analysis of inhibitions of *wnt1* (left) and *notum* (right). *wnt1* and *notum* RNAi strongly produce ectopic head or tail regeneration, respectively, in both amputation and held-open incision contexts but not at incisions that heal normally, though these genes are activated at any injury site. (E) Model depicting the influence of injury-induced genes on regeneration outcomes. All injuries trigger expression of a similar set of wound-induced genes. Minor injuries complete the repair process then downregulate these genes, so the net effect is lower expression levels for a shorter time period. Minor injuries allowed to remain open for a sufficient time period (dotted line, 3 days versus 1-2 days in planaria) can sustain wound-induced expression which functionally contributes to regeneration, similar to amputations.

Injuries modify existing tissue in myriad ways and cannot be predicted in advance, highlighting the problem of how regeneration replaces missing tissues with high fidelity. Here we show that regeneration occurs as the outcome of sustained and elevated injury responses that generically activate to low levels at minor injuries. We find that the generic early expression of *wnt1* and *notum* is likely not sufficient for head or tail regeneration, whereas conditions allowing for sustained expression correlate with functional involvement in this process. We identify a critical time for regeneration commitment after the initial responses to wounding (at 2-3 days), indicating the importance of sustained injury responses for blastema formation. Whereas early expression of pro-regenerative signals such as *wnt1, notum,* and *follistatin* activate in pre-existing muscle cells at the wound site, sustained expression beyond 2 days occurs in signaling centers composed of newly differentiated muscle cells that are descended from stem cells (*11, 19, 27–31*), and thus could account for the irreversible commitment toward regeneration. Consistent with this model, transplantation of *notum-*expressing regions of the intact planarian head tip into a body flank incision site is sufficient to induce ectopic head outgrowth (*32*). We suggest that generic activation of wound-responsive genes provides a mechanism to query many possible injury types, while sustained activation caused by major injury and repatterning enables the formation of organizing centers that drive subsequent regeneration.

The deployment of a mechanism to probe injuries generically, followed by triggering regeneration upon their persistence, could be widespread. In Acoels, diverged from planarians over 550 million years, a pro-regenerative Neuregulin gene is activated in muscle cells transiently after minor incision injuries resolved by wound healing, but its expression endures only after amputations that cause blastema formation (*33*). In addition, in *Hydra,* ectopic regeneration occurs by sustaining a minor puncture injury if the original head is also removed (*34*), and in axolotls, ectopic limb regeneration can be induced without an amputation by diverting a nerve into proximal injury sites made at critical patterning boundary regions (*35*). Many cell and developmental processes integrate continuous signal information over time to achieve discrete outcomes. Our findings reveal a widespread use for generic injury programs to drive regeneration, dependent not on missing tissue but on the persistence of wound-induced signals.

## Acknowledgements

We thank all members of the Petersen lab for critical comments and thoughtful discussion. We thank A. Liu, K. Nyberg, Prof. R. Carthew, Prof. S. Blythe, Prof. K. Lane, and G. Alvarado for helpful feedback on the smFISH procedures and analysis. We thank the Keck Biophysics Facility, a shared resource of the Robert H. Lurie Comprehensive Cancer Center of Northwestern University supported in part by the NCI Cancer Center Support Grant #P30 CA060553, for purifying the smFISH probesets. Coding for implementing the smFISH analysis pipeline to run BigFISH and associate spots to segmented nuclei, the hurdle negative-binomial model for analysis of smFISH spot counts, and the modeling of RNAseq data as an impulse function was conducted with help from Claude Sonnet 5 and ChatGPT v5, verified manually, and code was executed on local computing environments. LLMs were not used in the generation or analysis of text for the manuscript.

## Funding

This work was supported by National Institutes of Health grant NIGMS R35GM149280 (to C.P.P.). The funders had no role in study design, data collection and analysis, decision to publish, or preparation of the manuscript.

## Author Contributions

Qingxu Guan: Conceptualization, data curation, formal analysis, investigation, methodology, validation, visualization, writing-original draft & preparation.

Christian P. Petersen: Conceptualization, funding acquisition, methodology, resources, formal analysis, supervision, writing-original draft & preparation

## Competing Interests

The authors declare that they have no competing interests.

## Data, code, and materials availability

Code for RNAseq analysis is deposited at GitHub (https://github.com/CPPetersenLab/RNAseq_Regen_vs_healing). Code for smFISH spot detection and cell segmentation is deposited at https://github.com/CPPetersenLab/wholemount_smFISH_quantification, and code for statistical analysis and plots comparing mRNAs per cell across conditions is deposited at https://github.com/CPPetersenLab/smFISH_spotcount_analysis. Raw and processed smFISH images are deposited at BioImage Archive (https://www.ebi.ac.uk/biostudies/BioImages/studies/S-BIAD4214).

## Supplementary Materials

## Methods and Materials

### Planarian culture

*Schmidtea mediterranea* planarians from the asexual strain CIW4 were reared in 1x planaria water (1.16 mM Sodium chloride, 1.0 mM Calcium chloride, 1.0 mM Magnesium sulfate, 0.1 mM Magnesium chloride, 0.1 mM Potassium chloride, 1.2 mM Sodium bicarbonate and adjusted to pH 7.5) and fed homogenized calf liver once per week and maintained at 19 degrees Celsius unless otherwise noted. Animals starved at least 5 days were used for experiments.

### RNAseq analysis

The publicly available bulk RNAseq timecourse dataset was downloaded from Planmine (https://planmine.mpinat.mpg.de/planmine/begin.do)(17) using the QueryBuilder function to identify the dataset “Time Series Analysis Result” and exported as log2FC-expression values normalized to 0-hour conditions for each dataset of head regeneration, tail regeneration, and incision timecourses, collected from the same tissue region near each wound site (Supplemental Data 1). Analysis to detect genes activated by injury was conducted in R by fitting the timecourse data to cubic splines with 4 degrees of freedom using limma, followed by false-discovery-adjusted F-tests comparing the fit parameter values to the null hypothesis of a flat trajectory and assessment of the peak maximum log2FC > 0. Heatmaps and analysis of expression differences were generated in R. Timecourse log2FC data for each condition timeseries was fit to a 4-parameter impulse function (A * sigmoid(B * (x - t1)) * (1 - sigmoid(B * (x - t2))) with non-linear least-squares using the Levenberg-Marquardt algorithm implemented in nlsm() from the minpack.lm package in R. Statistical tests comparing parameters from the impulse model or comparing maximal expression were conducted in R and described in each legend.

### smFISH histology

DNA probes for smFISH were designed using OligoMiner(*35*) setting a length range of 20-30 nucleotides and a Tm range of 45-65 degrees and avoiding homopolymer runs of 3-7 nucleotides. The 48 oligos with the highest Tms in this set were chosen for probe synthesis for each target gene. Oligos were ordered from IDT and prepared by standard desalting at 10nmol scale in plate format, and the sequences used in this study are listed in Supplemental Data 2. Each oligo was resuspended in 40 ul for a final concentration of 250 micromolar, then pooled by combining 5ul of each stock together, with visual verification of solubility and storage of this mixture at −20 degrees Celsius. Probe labeling was conducted following using Terminal Transferase to attach ddUTP-conjugated dyes to the 3’ end of each oligo in the pool as previously described (*36*). ddUTP-dye conjugates were prepared by conjugation of NHS-ester dyes (NHS-ATTO 565, Sigma 72464; NHS-ATTO 633, Sigma 01464) with Amino-11-ddUTP (Lumiprobe 25040). DNA oligos were labeled using Terminal Transferase (New England Biolabs, M0315L) and the ddUTP-dye conjugates, followed by ethanol precipitation with linear acrylamide as a carrier. Labeled oligos were purified by HPLC purification at the Kecks Biophysics facility at Northwestern University, as described previously (*37*). Whole planarians were fixed for smFISH as described previously (*38*) by treating with 7.5% N-Acetyl-Cysteine in 1xPBS for 5 minutes, followed by incubation in 4% formaldehyde in PBSTx (1xPBS with 0.3% Triton-X100) for 17 minutes, washing twice with PBSTx for 7 minutes, incubation in Methanol at −20°C at least 1 hour and storage up to a month. Samples were recovered to room temperature transferred into 1xPBSTx then into 1xSSC, then bleached in a solution of 0.36% H2O2, 5% formamide, and 10X SSC, and placed under bright light for 2-4 hours. Animals were treated with proteinase K (0.01 mg/ml) in PBSTx with 0.1% SDS for 10 minutes at room temperature, followed by post-fix in 4% formaldehyde in PBSTx for 10 minutes. Animals were incubated in a prehybridization buffer (30% formamide in 2xSSC) for 2 hours at 30 degrees Celsius, followed by incubation in hybridization buffer (25% formamide, 2xSSC, 1mg/ml yeast RNA, 10% dextran sulfate, 0.02% BSA, 2mM Vanadyl Ribonucleoside Complex) containing 3ul of HPLC-purified labeled DNA probe mixture in 650 ul of hybridization buffer and incubated for at least 18 hours at 30 degrees Celsius. After hybridization, animals were incubated with a series of 15-minute washes at 30 degrees Celsius: 3 times with pHyb (30% formamide in 2xSSC), 3 times with an equal mixture of pHyb and 2xSSC, 2 times with 2xSSC. Nuclei were labeled by incubating 2 hours with 1:1000 DAPI solution in 2xSSC at room temperature, then washed for 10 minutes with 2xSSC at room temperature before storing at 4 degrees for up to 2 weeks prior to mounting immediately before imaging. Animals were mounted between a square 22×22mm coverslip (Fisher 12541B) and flattened evenly with an underlying round 15mm diameter coverslip (Electron Microscopy Sciences 72195-15) in GLOX buffer (2xSSC, 0.4% glucose, 10mM Tris-pH 8.0, 37 ug/ml Glucose Oxidase (MP biosciences 195196), 40 ug/ml Catalase (Sigma C3515), 2mM Trolox (Sigma 238813)). The assembly was mounted on a glass slide using silicone spacers (Grace biolabs 664504) to hold the square coverslip for imaging.

### smFISH imaging and analysis

Imaging was performed using a Leica Stellaris 5 laser confocal scanning microscope with a 40X glycerol objective (NA1.25) and acquiring 2048×2048 images at 600Hz and bidirectional scanning at 2.2x confocal zoom, with sequential scanning to separately detect each channel. Laser power was 10% and gain set to 100%, and 6-8x line averages collected. Voxel sizes were set to optimal by the Leica user manual, typically at 64 nm in x- and y-axes and 361nm in the z-axis, so that mRNA spots occupied between 5-8 pixels in the x-y plane and 3-5 in the z-axis. Tile scans were collected on whole-mount tissue covering all the injury sites. Z-stack sizes were determined from each experiment to include all of the target-expressing cells of the region of interest on either the dorsal or ventral sides of the animal. Images of the tail region were tile scans that collected all regions posterior to the pharynx. Images of wound-sites were tile-scans that encompassed the whole wound edge and included ∼300-microns away from the wound site.

smFISH data analysis was conducted using the big-fish package from FISH-quant v2 (*23*), which applies local maximum set to a minimum of 2 pixels and Laplacian of Gaussian (LoG) filters (set to 1.5 in the x- and y-axes and 2 in the z-axis) to detect local peaks across the whole image. The big-fish package calculates an optimal threshold for each image using an elbow curve. Because some samples under investigation had very few real spots (e.g., 0-hour conditions), in order to compare images that have many versus few actual spots, we selected the highest optimal threshold across samples in each experiment. Nuclei segmentation was conducted in StarDist 0.8.2 using a custom model trained on samples not used in the analysis. To train the model, 10 Random 500X500 pixel regions of nuclei images were selected from one dataset for ground truth assessment of nuclear regions by manually drawing using labkit in FIJI/ImageJ. 8 images were used for model training and 2 were used for testing. Images of fields of nuclei were maximum-projected every 10 z-slices (3.61μm), and 2D nuclear segmentation performed. These segmented nuclear ROIs were then expanded by 20 pixels in the x-y plane in a non-overlapping manner in order to estimate cell boundaries. In order to prevent overcounting cells, ROIs between successive max-projected regions were combined if they represented the same nucleus, defined as having greater than 15% intersection-over-union between the two objects and the overlapping region greater than 35% of the larger object. Finally, 3D coordinates of the centroid of identified spots were projected onto each ROI, and spots falling into the borders of segmented nuclei were assigned to those nuclei.

smFISH per-cell spot-count data were fit to a hurdle negative-binomial model using the glmmTMB package in R. The hurdle component was modeled as logistic function to account for the large fraction of cells near wound sites that are not injury-responsive to expression (and therefore have zero mRNA counts). A zero-truncated nbinom2 function (variance = μ + μ²/θ) modeled the magnitude of expression among responsive cells (with mRNA counts > 0) to account for overdispersion among mRNA-expressing cells as a typical consequence of expression bursting in eukaryotic transcripts detected by smFISH(*39*). The modeling included biological replicates as condition-specific random effects to avoid pseudo-replication and account for inter-replicate variability. Models were diagnosed using DHARMa to simulate data with 1000 replicates to verify lack of residual dispersion. Wald’s Type III ANOVA followed by post-hoc computation of least-squared means and Tukey-adjusted pairwise comparisons were conducted to calculate adjusted P-values, testing for differences in model-adjusted mean counts for each condition. Calculation of P-values for injury-responsiveness versus zero-hour control conditions were FDR-adjusted. Adjusted P-values less than 0.05 were considered significant.

### Tyramide FISH

Tyramide FISH was conducted as previously described (*38*) by fixing animals with 7.5% N-Acetyl-Cysteine in 1xPBS then 4% formaldehyde in PBSTx, incubated in methanol for at least 1 hour at −20 degrees Celsius, bleached (in 5% formamide, 0.5x SSC, 1.2% H2O2) over a bright LED light source, then treated with proteinase K and post-fixed in 4% formaldehyde as described above. Animals were incubated in preHyb (5xSSC, 50% deionized formamide, 0.1 mg/ml yeast RNA, 1% tween) for 2 hours at 56 degrees Celsius then hybridization buffer (5xSSC, 50% deionized formamide, 0.1 mg/ml yeast RNA, 1% tween, 5% dextran sulfate) containing digoxigenin- or fluorescein-labeled antisense RNA probes generated by in vitro transcription using T7 RNA polymerase. Animals were washed twice each with prehybridization buffer preHyb, an equal mixture of preHyb and 2xSSC with 0.1% TritonX-100, 2xSSC with 0.1% TritonX-100, then 0.2xSSC with 0.1% TritonX-100. Animals were blocked with 5% horse serum, then incubated with anti-digoxigenin-POD (Sigma 11207733910, RRID: AB_514500) or anti-fluorescein-POD Sigma 11426346910, RRID: AB_840257) antibodies overnight at 4 degrees, followed by tyramide development as previously described (*38*). Sequences for *wnt1, notum, sFRP-1,* and *fzd4* riboprobes were described previously (*10, 18*).

### RNAi

dsRNAs to inhibit *wnt1* and *notum* were generated through in vitro transcription of sense and antisense RNA using T7 RNA polymerase. dsRNA was mixed with homogenized calf liver at a final concentration of ∼0.5 mg/ml and fed to animals 2-3 times per week 8 times, with a 2-day interval following the final feeding prior to surgery. Sequences for *wnt1* and *notum* dsRNAs were described previously with prior verification of efficient knockdown (*10, 18*).

### Immobilization to prevent incision sites from fusing

Prior to surgery, animals were briefly incubated in Holtfreter’s solution for less than 1 minute. Animals were mounted on a small piece of Whatman 50 filter paper (Cytiva cat No.1450-090) dampened with Holtfreter’s solution on an aluminum plate cooled by crushed ice, and a transverse incision was made using a fine blade. After incision, the wound edges were separated by pushing the animal gently with forceps. Then, ∼200μL of 5% low-melt agarose (Sigma A2576) prepared in planarian water and held at 32°C in a water bath was added with a cut pipette tip to cover the whole animal and solidified over 1-2 minutes. The filter paper housing the embedded animal was transferred to a 35mm petri dish, and the agarose was covered with a small piece of cigarette rolling paper dampened with Holtfreter’s solution, followed by addition of 700μL Holtfreter’s solution to the dish to prevent the animal from drying. The animals were incubated in these chambers at 15°C until release 24-72 hours later as indicated in the text. To release and recover the animal, agarose blocks from multiple animals were combined by gently pushing them off from Whatman paper into a new petri dish, followed by submerging all such blocks with room-temperature planarian water, then maintained at room temperature. Animals crawled out of the agarose within 30 minutes. For successful wound site and animal immobilization, it was important to use both agarose embedding and also maintain temperature at 15°C. Therefore, any experiments comparing other treatments to the held-open incisions were also conducted at 15°C, as stated in the text.

---

**Figure S1.**
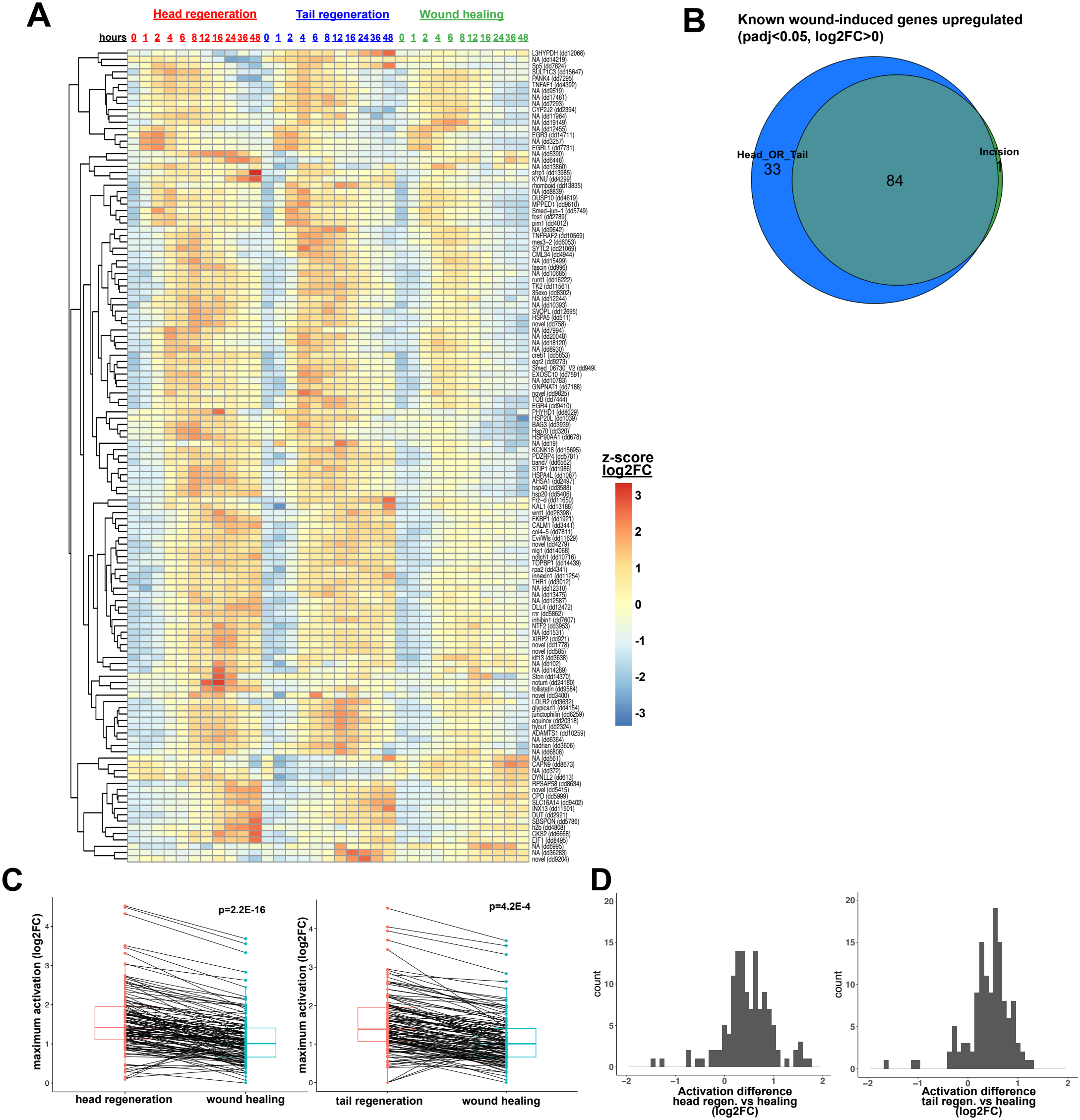
Analysis of timecourse bulk RNAseq from amputations versus incisions. (A) Heatmap of previously identified wound-induced genes (Wurtzel et al 2015) as in Figure 1A, showing all gene names. Log2FC expression values compared to 0-hours for each condition were z-score scaled across the three conditions for each gene. (B) Venn diagram analyzing the overlap of wound-induced genes by condition. 117/129 genes previously identified as wound-induced in planarians^8^ were detected as induced in head or tail regeneration in this dataset. 84/117 (72%) of genes significantly activated by amputation were also significantly activated by incision injuries in this dataset (padj<0.05 and log2FC>0). (C) Plots of maximum log2FC activation comparing head regeneration versus incision (left) and comparing tail regeneration versus incision (right). Dots show values for individual genes and lines connect genes across the compared treatments. Wound healing resulted in systematically lower maximum activation values than head regeneration (p=2.2E-16, two-tailed paired t-test) or tail regeneration (p-4.2E-4 two-tailed paired t-test). (D) Histogram of maximum activation differences between head regeneration versus wound healing after incision (left) and between tail regeneration versus wound healing after incision (right).

**Figure S2.**
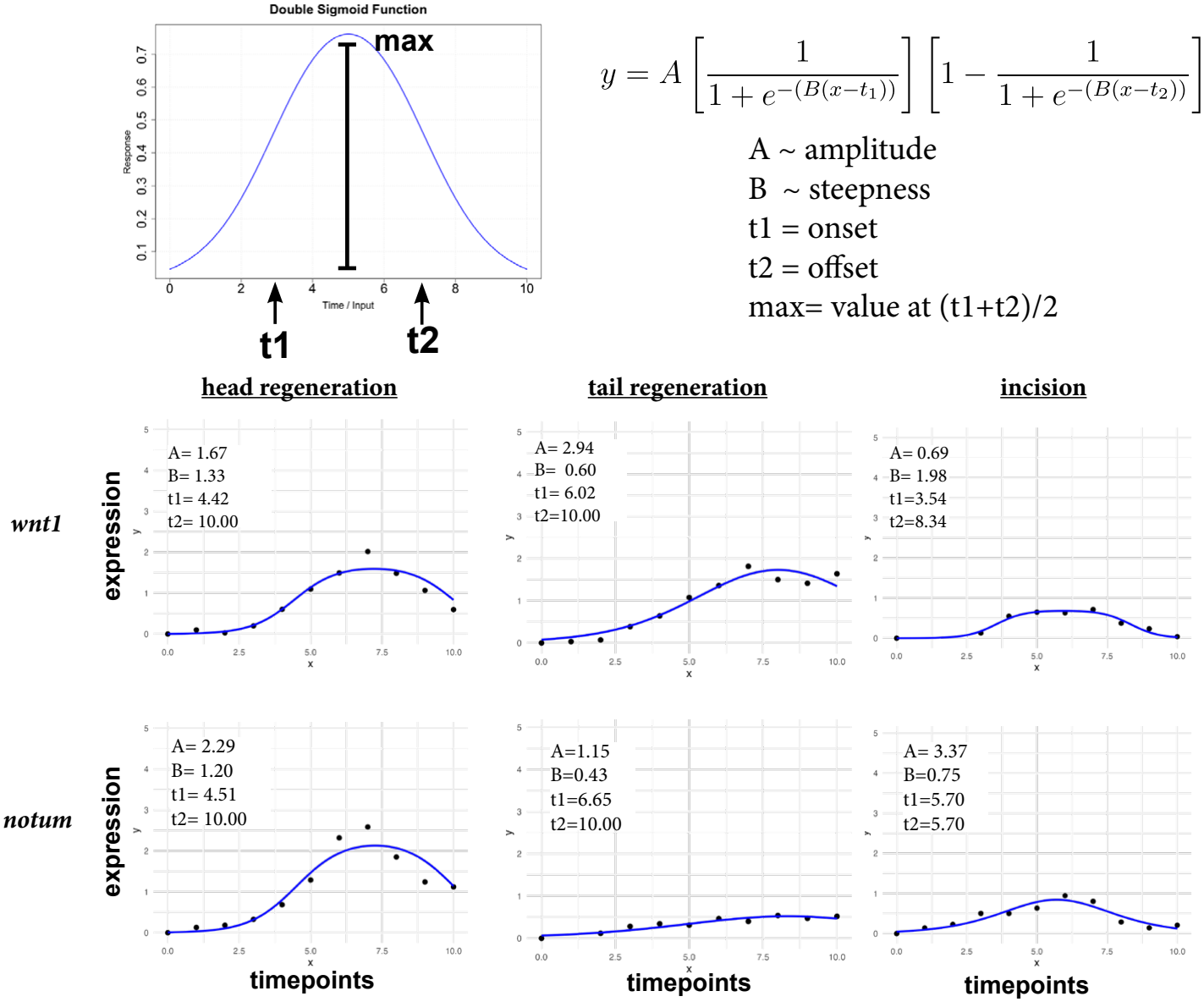
Fitting expression profiles to impulse functions. (Top) Plot of an impulse function as a double sigmoid with key parameters and equation indicated on the right. t1 and t2 times define onset and offset times, and the max value is related to all parameters and occurs at the value of the function where t=(t1+t2)/2. (Bottom) Impulse models for for *wnt1* and *notum* are shown, with best-fit parameters described for each condition. Plots show individual log2FC expression values with overlay of model prediction (blue curve) and plotted on a common y-axis. The x-axis displays ordered timepoints in the set (0h, 1h, 2h, 4h, 6h, 8h, 16h, 24h, 36h).

**Figure S3.**
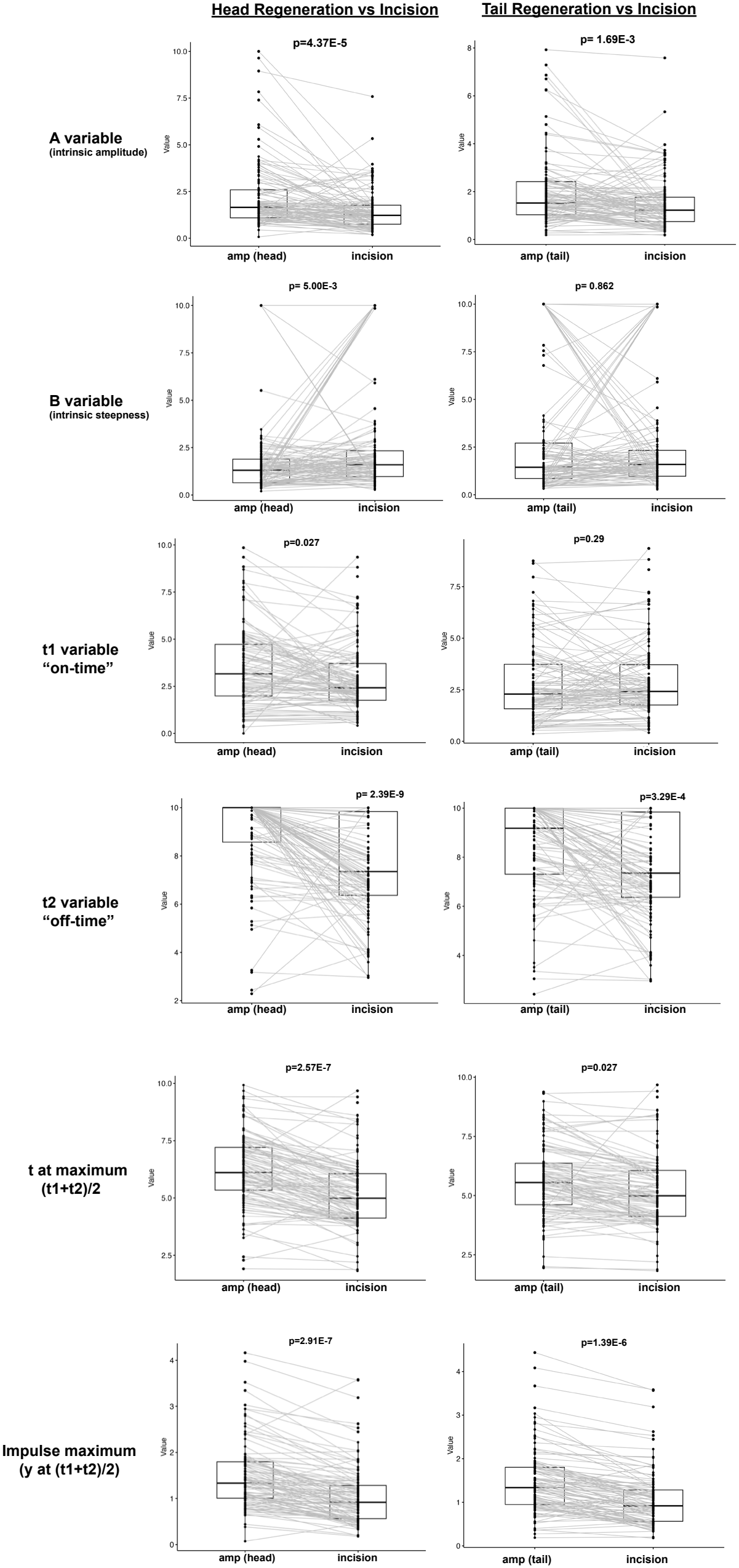
Comparison of impulse function parameters modeled across all wound-induced genes. The timecourse expression data of genes previously identified as injury induced (Wurtzel et. al. 2015) were modeled to impulse functions and the underlying parameters described in Figure S2 were plotted across all wound-induced genes in the dataset. Dots represent genes, and lines connect the same gene across indicated conditions. For t1, t2, and tmax plots, y-axis time values show ordered timepoints in the series (0h, 1h, 2h, 4h, 6h, 8h, 12h, 16h, 24h, 36h). P-values are from two-tailed Wilcoxon signed-rank tests comparing incision conditions to head or tail regeneration as indicated.

**Figure S4.**
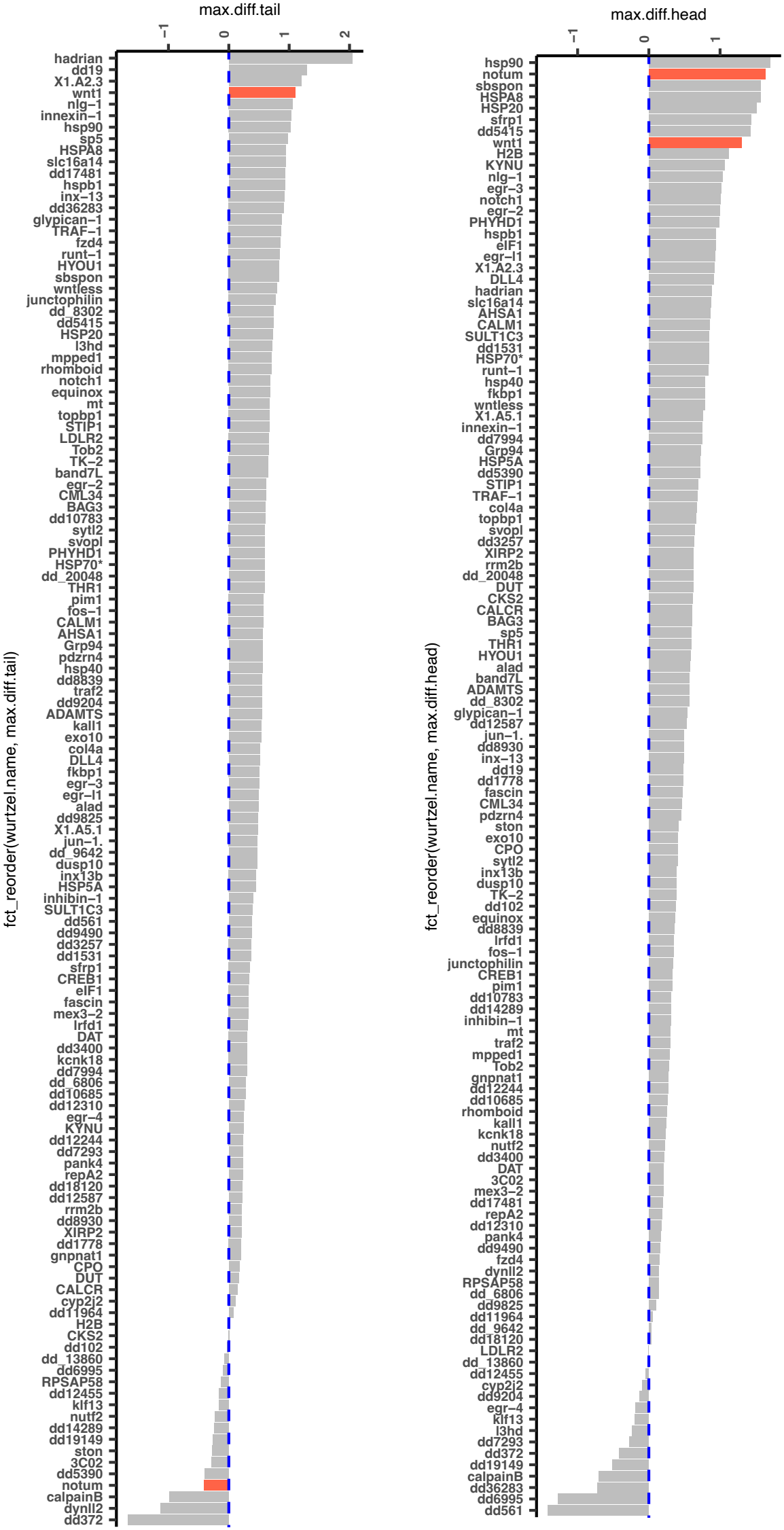
Maximum log2FC activation difference between amputation and incision conditions Figure S4. Wound-induced genes ordered by differential expression in amputation versus wound-healing after incision. Ordered boxplots showing the maximum expression activation difference between tail regeneration after amputation and wound healing after incision (left) and between head regeneration after amputation and wound healing after incision (right), with *wnt1* and *notum* indicated. *notum* expression is known to be restricted to anterior-facing wounds and is not enriched in tail regeneration versus incisions. *wnt1* and *notum* (red) are among the top genes differentially expressed in head regeneration versus wound healing after incisions.

**Figure S5.**
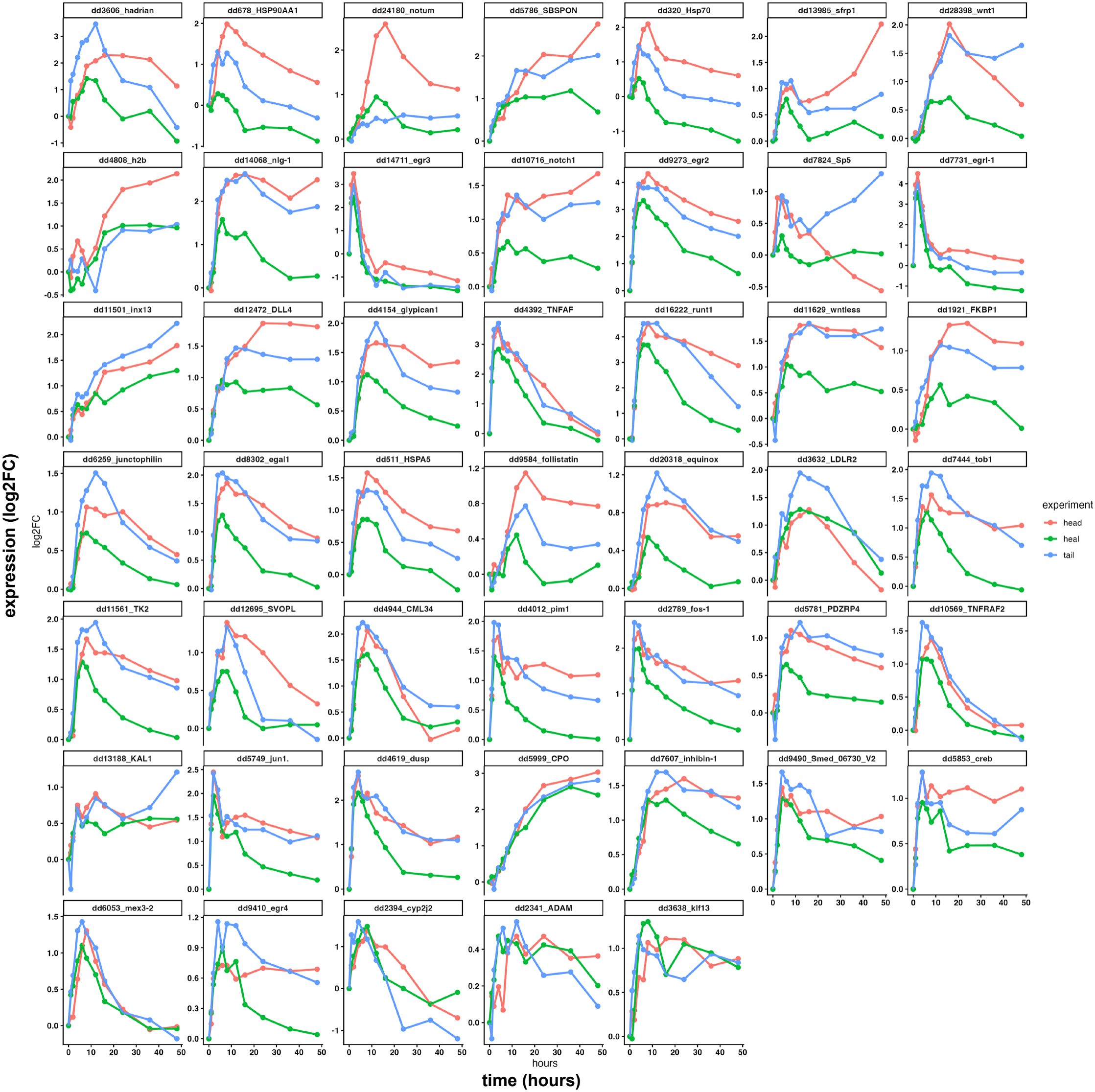
Plots of wound-induced expression across individual genes. Expression behavior of 47 genes previously identified as wound-induced^8^ in head regeneration (red) versus tail regeneration (blue) versus healing from an incision injury (green) as log2FC expression values scaled individual for each gene. Plots are displayed in descending order of difference in maximal activation between either tail or head regeneration versus incision (highest difference chosen per gene). Genes displayed variation in their relative responses to regeneration versus wound healing. Dresden transcriptome identifiers (eg., dd24180) are indicated for each gene.

**Figure S6.**
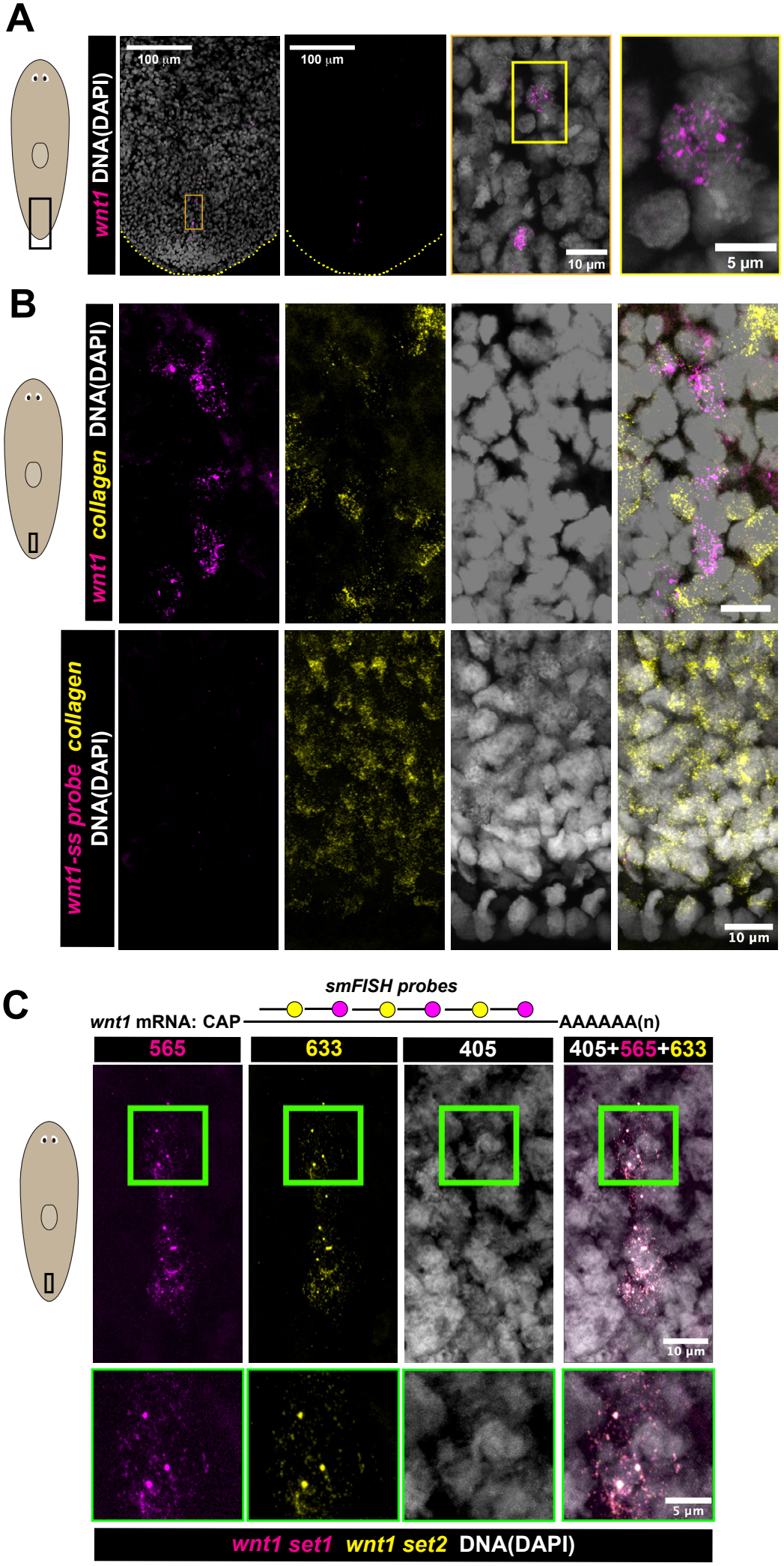
smFISH controls. (A) Whole-mount smFISH of *wnt1* and imaging of the tail region. (Left) *wnt1* is expressed in a stripe of cells at the posterior dorsal midline. (Right) Successive zoom-ins showing *wnt1+* cells and *wnt1* mRNA spots. (B) Comparison of smFISH using antisense *wnt1* probes (top) versus sense-strand *wnt1* probes (top), counterstained with smFISH against *collagen*. Images were collected on whole tails, and the posterior dorsal midline region is shown. *wnt1* transcript was detected in an expected pattern using antisense *wnt1* probes and signal was not detected above background using sense-strand *wnt1* probes. (C) Specificity control using non-overlapping sets of *wnt1* probes labeled with different fluorophores (atto565 in magenta and atto633 in yellow) as illustrated in the cartoon above. Columns indicate visualizations of each channel as indicated, with white dots in the right panel indicating overlap in space. The same mRNA spots are co-labeled by separate sequences targeting *wnt1*. Scale bars have the indicated length in (A) and (C) and 10 microns in (B).

**Figure S7.**
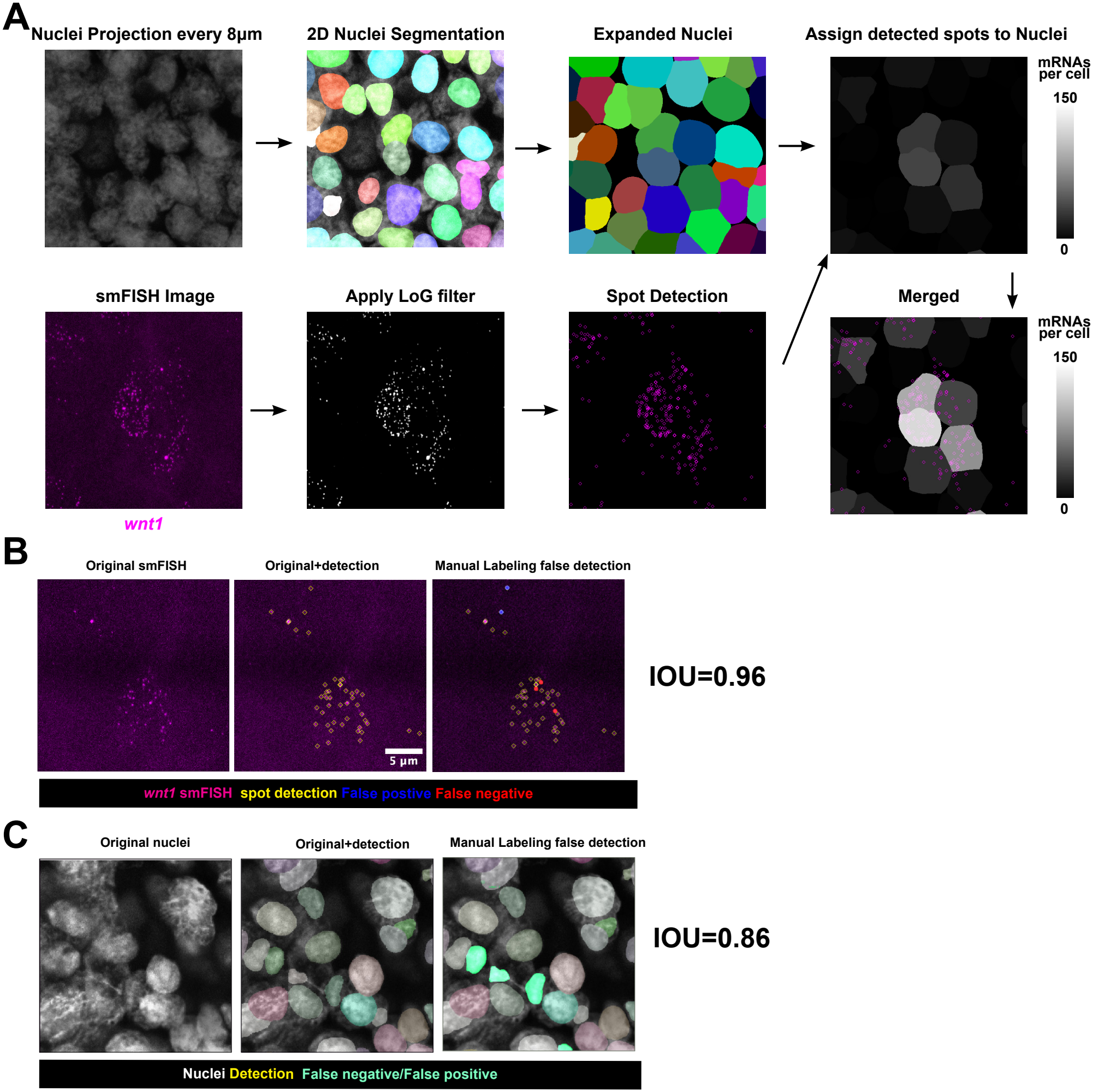
smFISH segmentation, spot assignments, and quality control. Segmentation and spot counting pipeline. Top, images from stitched 3D tile-scans were z-projected every 8 microns to generate a stack of pseudo-2D slices used for 2D segmentation (StarDist), and nuclei were expanded to create regions of interest (ROIs) that approximate cell territories. Bottom, smFISH spots were identified and counted from image stacks using BigFISH after a LoG filter, then spots assigned to cell ROIs. Threshholds were set using using BigFISH default parameters and set to the highest threshold detected across all conditions probed to detect the same mRNA. A step of cell aggregation was included by merging cells and associated mRNA counts whose ROIs were present in adjacent pseudo-2D slices. ROIs were colored using mRNA per cell. (B) Verification of spot detection by comparison to ground-truth manual spot counting, showing a zoomed-in slice with overlay of raw image plus spot detection plus shown here with false positives (blue) and false negatives (red) and true positives (yellow) indicated. Manual spot counting detected 357 true positives, 10 false positives and 5 false negatives for an Intersection-Over-Union (IOU) score of 0.96. (C) Verification of nuclear segmentation by comparison to ground-truth manual scoring, showing raw image of nuclei, overlay of nuclei with detected ROIs (middle panel, yellow overlay), and annotation of ROIs with false positives/negatives (right panel, green overlay). Analysis of 6 randomly selected regions yielded 109 nuclei correctly assigned, 13 false positives and 5 false negatives (IOU score of 0.86).

**Figure S8.**
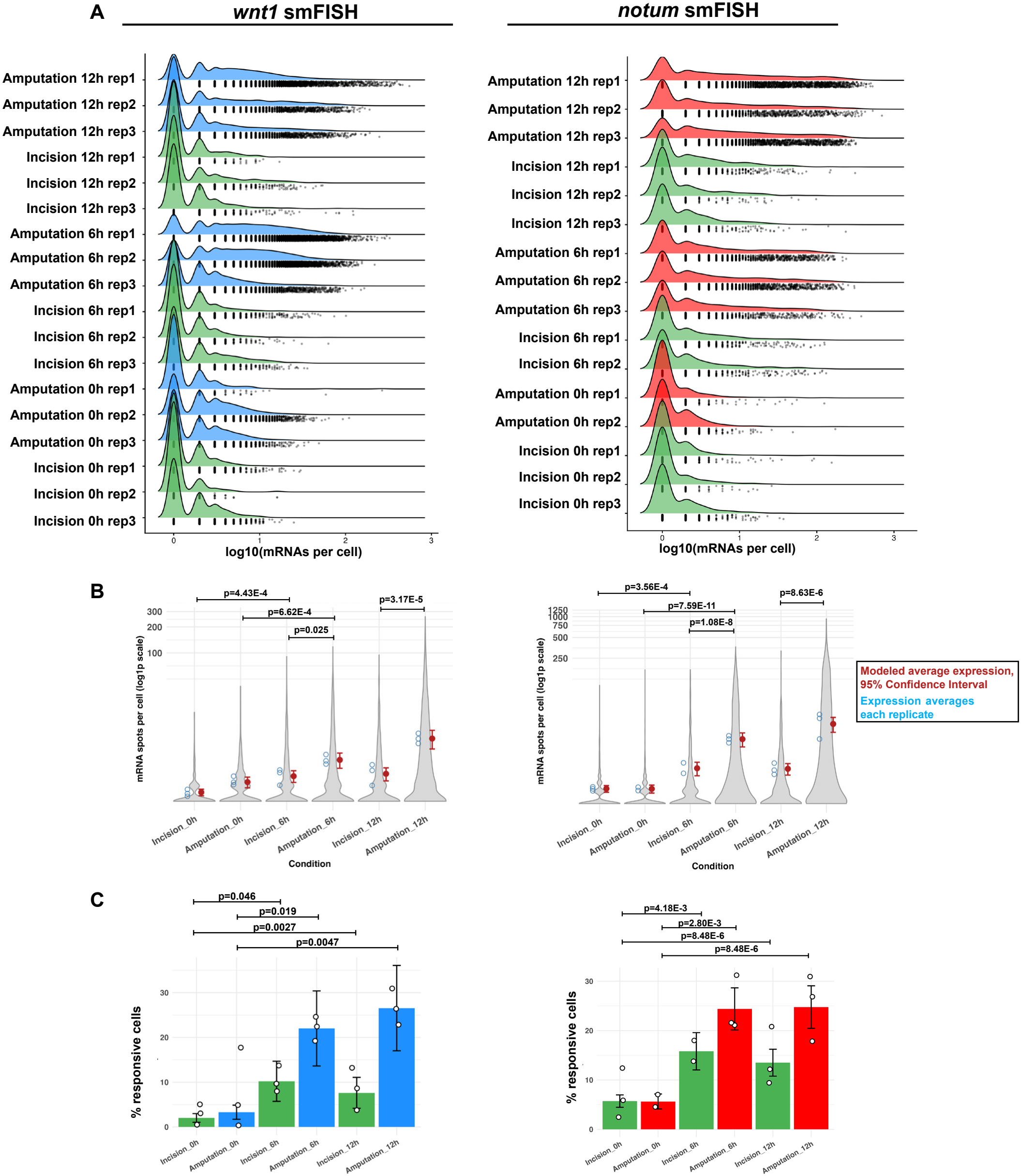
smFISH additional data. (A-B) Plotting mRNA spot counts per cell data as measured by smFISH to analyze the impact of surgery type and response time to expression of *wnt1* at posterior-facing wounds (left) and *notum* from anterior-facing wounds (right) from the datasets displayed in Figure 2. Labels indicate surgical treatment (incision versus amputation), time analyzed after surgery (0h, 6h, 12h) and biological replicate (rightmost numbers). (A) Ridgeplots showing mRNA spot density of responsive cells with greater than zero spot counts overlayed with mRNAs per cell displayed as jittered scatterplots, plotted on a log10 scale. Density curves are uniformly enlarged to show distributions of positive cells. (B) Analysis of mRNA expression per cell by smFISH as violin plots averaged across replicates for each condition (grey), overlayed with mean expression of responsive cells (mRNA counts >0) for each replicate (blue circles) and modeled average expression per condition from the hurdle negative-binomial model (red dots) and 95% confidence intervals (red bars). Pairwise Tukey-adjusted P-values from the hurdle negative-binomial model show *wnt1* and *notum* are activated by incision and amputation, and that amputation causes higher average expression per cell. (C) Analysis of percentage of responding cells passing the hurdle from smFISH analysis and modeling. Bar graphs show model-generated averages of cells that had any mRNA expression, as determined from the hurdle negative-binomial model, bars show standard error of the model, with raw fractions of cells with mRNA>0 plotted as white dots for each biological replicate. FDR-adjusted P-values are indicated for testing whether treatments caused a change to the fraction of responding cells with respect to the corresponding 0h control and were calculated from the hurdle negative-binomial model (see Methods). (B-C) *wnt1* (left) and *notum* (right) datasets were analyzed from the data depicted in (A).

**Figure S9.**
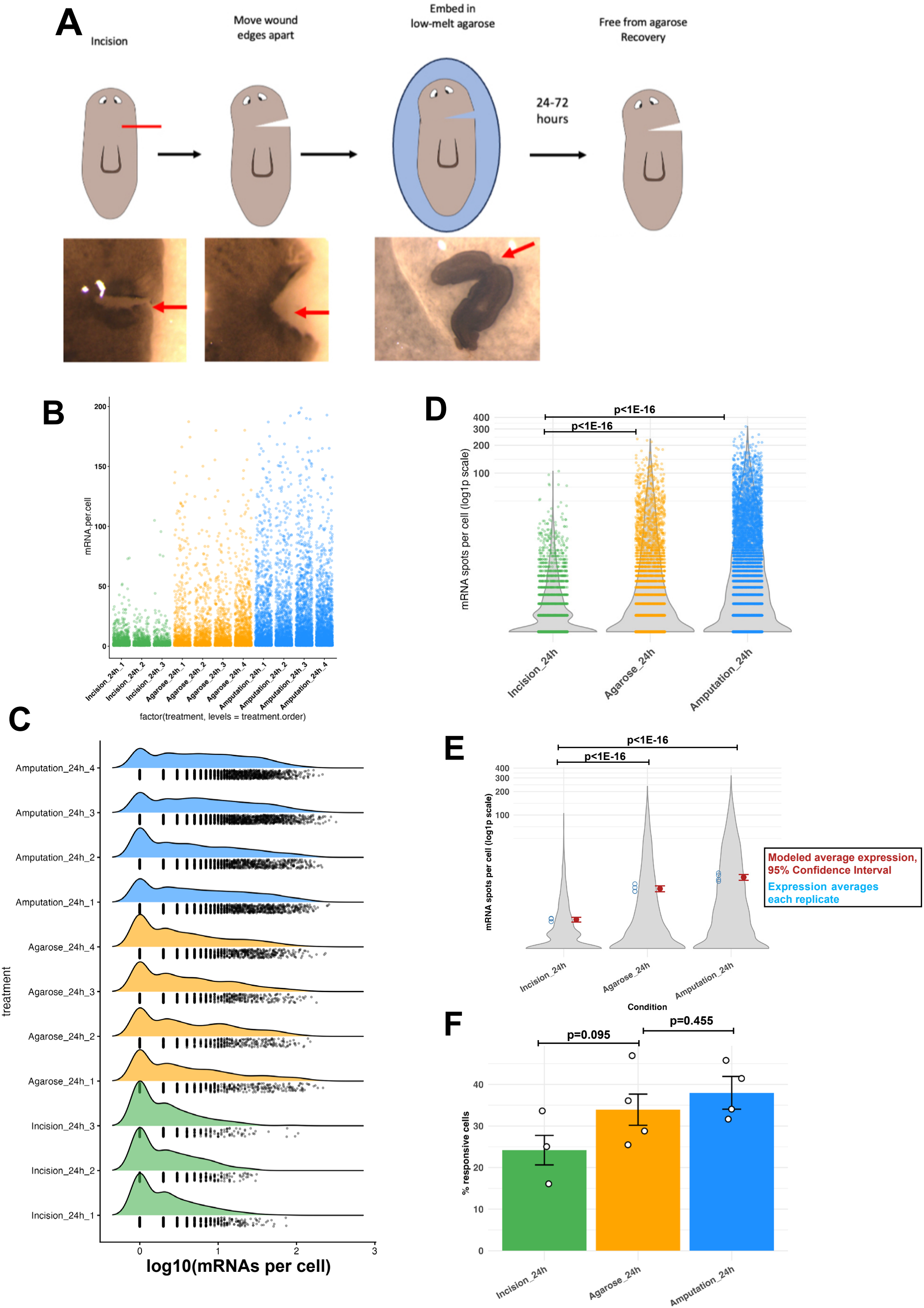
Method to immobilize animals and prevent wound closure, and additional smFISH data of *wnt1* expression from held-open wounds. (A) Strategy to prevent wound edges from reassociating after incisions. Animals were placed on filter paper, incised, then wound edges moved apart with the side edge of a sharp blade, followed by immersion in low-melt agarose kept at 30 degrees Celsius while on a damp pad. The pad was covered with thin paper and animals maintained at 15 degrees Celsius for 1-3 days followed by carefully removing animals from the agarose block and recovery. The combination of both agarose embedding and 15 degrees Celsius was necessary to prevent animals from moving during the procedure. Therefore, tests comparing to condition of preventing wound closure with this assay were all conducted at 15 degrees. (B-E) Additional data using smFISH to analyze the effect of preventing wound closure on *wnt1* expression. (B) *wnt1* mRNA spot counts per cell displayed as a linear-scale jittered scatterplot for each biological replicate across conditions. (C) Ridgeplots showing mRNA spot density of responsive cells with greater than zero spot counts, overlayed with mRNA spots per cell displayed as jittered scatterplots, and plotted on a log10 scale. Density curves are uniformly enlarged to show distributions of positive cells. Labels indicate surgical treatment (incision versus amputation), time analyzed after surgery (0h, 6h, 12h) and biological replicate (rightmost numbers). (D) Plot overlaying mRNAs per cell density (gray) and mRNAs per cell detected (colored dots), aggregated across biological replicates for each condition and plotted on a log10 scale. (E) Analysis of mRNA expression per cell by smFISH as violin plots averaged across replicates for each condition (grey), overlayed with mean expression of responsive cells (mRNA counts >0) for each replicate (blue circles) and modeled average expression per condition from the hurdle negative-binomial model (red dots) and 95% confidence intervals (red bars). (D-E) Adjusted P-values show outcomes of tests for means of mRNA spots / cell of responsive cells (ie with mRNA >0) as determined by the hurdle negative-binomial model and pair-wise comparison of all conditions (Tukey-adjusted p-values). (F) Analysis of percentage of responding cells from smFISH analysis and modeling. Bar graphs show model-generated averages of cells that had any mRNA expression, as determined from the hurdle negative-binomial model, bars show standard error of the model, with raw fractions of cells with mRNA>0 plotted as white dots for each biological replicate. FDR-adjusted P-values are indicated for testing whether treatments caused a change to the fraction of responding cells with respect to the corresponding 0h control and were calculated from the hurdle negative-binomial model (see Methods). *wnt1* (left) and *notum* (right) datasets were analyzed from the data depicted in (A).

**Supplemental Data 1.** RNAseq analysis, significance testing for expression across the timeseries for the whole dataset and for the subset of 129 previously defined wound-induced genes (Wurtzel et al, 2015).

**Supplemental Data 2.** DNA oligo sequences used for single-molecule FISH probes.

## Notes

### Competing Interest Statement

The authors have declared no competing interest.

